# Temporal Organization of ERP Incongruency Effects Across Algebraic, Graphical, and Lexical Sequences

**DOI:** 10.64898/2026.12.13.773737

**Authors:** María Guadalupe Yáñez-Ramos, Andrés Antonio González Garrido, Daniel Zarabozo Enríquez de Rivera

**Author notes:** Correspondence: María Guadalupe Yáñez-Ramos. Department of Physiology and Biomedical Engineering, Mayo Clinic, Rochester, MN, USA.

## Abstract

Algebraic evaluation, language comprehension, and image interpretation all require incoming information to be assessed against context. Whether this shared demand is accompanied by a common temporal organization remains unclear. We recorded event-related potentials (ERPs) in 42 adults judging congruent and incongruent endings of algebraic, graphical, and lexical sequences. The tasks shared a four-element presentation structure, timing, and response requirements. Conventional amplitude analyses characterized the congruency effects, and an exploratory analysis quantified their negative and late-positive area midpoints using 50% fractional-area latency. Incongruent endings slowed responses in all three domains and elicited broadly negative-to-positive difference waveforms, with domain-dependent amplitude and scalp distributions. The temporal relationships, however, differed across domains. Graphical sequences showed an earlier negative-area midpoint than algebraic and lexical sequences, whereas lexical sequences showed a later positive-area midpoint than algebraic and graphical sequences. Algebraic sequences showed a shorter interval between the two midpoints than either comparison domain. Thus, domain differences were not captured by a uniform acceleration or delay of the response. Shared contextual sensitivity coexisted with distinct temporal profiles, with algebraic evaluation distinguished by a shorter separation between negative and late-positive features. These findings extend cross-domain comparisons beyond the presence of individual ERP effects, showing that their temporal relationships provide additional information about the organization of contextual evaluation.

**Impact Statement:** Algebraic evaluation can resemble language and image processing in sensitivity to context without sharing the same temporal profile. Under common presentation and response requirements, algebraic sequences showed a shorter interval between negative and late-positive ERP area midpoints than graphical or lexical sequences, rather than a uniformly earlier response. These findings extend cross-domain comparisons to operations on monomials and show that similarities in individual ERP effects do not establish a common temporal organization of contextual evaluation.

## Introduction

Evaluating an algebraic result requires relating a candidate solution to the operation and terms established by the preceding expression. Language comprehension and the interpretation of meaningful images likewise depend on relating incoming information to context, although the information supporting that evaluation differs across domains (Kutas & Federmeier, 2011). This raises a question for mathematical cognition: does the shared requirement to evaluate contextual compatibility extend to how that evaluation unfolds over time? Establishing cross-domain similarities requires considering not only whether context influences processing, but also whether those influences have a comparable temporal organization.

Event-related potentials (ERPs) provide evidence for both convergence and differentiation. Semantically incongruent sentence endings elicit a negative-going N400 response (Kutas & Hillyard, 1980), whose amplitude is sensitive to contextual expectancy and semantic association (Kutas & Hillyard, 1984). Subsequent research has shown that the N400 is sensitive to contextual support across linguistic and nonlinguistic materials, rather than exclusively to anomalies or errors (Kutas & Federmeier, 2011). Importantly, Niedeggen et al. (1999) reported similarly distributed negative effects between 300 and 500 ms for incongruent multiplication solutions and inappropriate sentence-final words. However, mathematical congruency effects do not map uniformly onto this component.

Dickson et al. (2018) showed that operand format influenced the expression of N400 and P300 effects during multiplication verification. Deng et al. (2025) subsequently observed N400 repetition effects for Arabic numbers across form-matching, arithmetic, and quantity tasks, but with a scalp distribution different from that observed for words. Thus, evidence of context-sensitive numerical processing does not establish an identical electrophysiological response across mathematics and language.

Task demands further shape the response to mathematical information. Avancini et al. (2014) found that arithmetic relatedness and numerical distance effects differed between implicit number matching and explicit arithmetic verification. Using a paradigm designed to separate contributing factors, Avancini et al. (2015) distinguished effects associated with arithmetic correctness, violations of strategic expectations, and physical stimulus mismatch. Positive activity also carries information about mathematical evaluation: Dickson and Wicha (2019) found that P300 amplitude during multiplication verification varied with problem size and solution correctness, including an interaction not evident in verification behavior. These findings make it important to distinguish sensitivity to mathematical relations from the additional demands of explicitly evaluating a result.

Research on pictures provides a complementary basis for cross-domain comparison. Ganis et al. (1996) found negative congruency effects for both words and line drawings completing sentences, with differences in scalp distribution and an earlier peak for pictures when the formats were intermixed. Federmeier and Kutas (2001) showed that responses to pictures reflected contextual fit, semantic organization, and perceptual predictability, but did not reproduce all response patterns observed for words. Moreover, McPherson and Holcomb (1999) distinguished an earlier, anterior N300 from later N400 activity during picture priming. Together, these studies indicate that contextual sensitivity can coexist with differences in the activity contributing to a negative effect. A graphical comparison therefore provides more than a nonverbal control: it tests whether similarities between mathematical and linguistic evaluation extend to contexts established through visual object information.

Later positive activity is similarly heterogeneous. DeLong et al. (2014) distinguished an anterior positivity to unexpected but plausible words from a posterior positivity to anomalous continuations. Other findings connect positive activity to task-related evaluation and decisions. Sassenhagen et al. (2014) found that the late positivity elicited by linguistic deviations was aligned with response timing. In perceptual decision-making, O’Connell et al. (2012) identified a supramodal signal tracking the accumulation of evidence toward a decision. These findings do not imply that all late positivities reflect the same mechanism. They instead caution against assigning a single interpretation to positive activity solely from its latency or polarity, particularly in tasks requiring explicit judgments.

Recent direct comparisons reinforce the need to examine more than one portion of the response. Ma et al. (2026) reported N400-range incongruency effects during both reading and addition in children, together with differences in latency and scalp distribution. Lebedkin et al. (2026) found broadly similar semantic-anomaly processing across symbolic arithmetic, verbal arithmetic, and factual statements, whereas structural-anomaly processing was more format-sensitive. Such findings show that convergence depends on the aspect of processing examined. Similarity in an earlier effect does not establish that later activity will show the same cross-domain relationships.

The relationships among ERP responses also matter for cognitive accounts of comprehension. Retrieval–Integration theory links N400 and P600 activity to interacting retrieval and integration processes (Brouwer et al., 2017), whereas Federmeier (2022) distinguishes context-sensitive meaning activation from additional operations that select and transform the activated information. Aurnhammer et al. (2024) provided evidence of within-trial coupling between N400 and P600 amplitudes. Although these accounts and findings do not establish a common processing architecture across domains, they motivate examining relationships among effects rather than treating each as an isolated marker. The temporal relationship between negative and positive activity is one dimension of this broader question.

What remains insufficiently characterized is whether cross-domain contextual sensitivity is accompanied by a consistent ordering of negative and late-positive timing, particularly during algebraic evaluation. One possibility is that domain differences largely preserve their ordering across the response: a domain with an earlier negative effect also has an earlier positive effect. Alternatively, the ordering may change between the two portions, producing different temporal separations. The latter pattern would make a single ranking of domains as earlier or later inadequate. This distinction concerns the organization of the recorded congruency effect, not necessarily the duration or independence of successive cognitive stages.

Algebraic sequences provide a relevant extension beyond arithmetic expressions composed only of numerals. Operations on monomials retain numerical demands while requiring a proposed result to be evaluated within an expression containing literal terms and specified mathematical relations.

Neuroimaging studies have reported differentiated patterns of brain activity during algebraic and linguistic operations (Monti et al., 2012), and during higher mathematical reasoning versus nonmathematical semantic judgments in expert mathematicians (Amalric & Dehaene, 2016). Such findings motivate examining cross-domain relationships without presuming shared neural substrates, but they do not determine the temporal characteristics of scalp-recorded congruency effects. Previous research has compared mathematical, pictorial, and linguistic combination processes (Bemis & Pylkkänen, 2013). The present question is different: whether the response to an incompatible completion exhibits comparable relative timing across these domains.

The comparison must nevertheless account for the limits of scalp-recorded activity. Delogu et al. (2025) showed that task demands and component overlap can influence whether language-related congruency effects appear monophasic or biphasic. Accordingly, differences in recorded timing cannot by themselves identify distinct processing stages or demonstrate that the same generators contribute across domains. We therefore refer to the negative and late-positive portions of the congruency effect descriptively, without assigning them invariant N400 or P600 identities. This approach permits comparison of their temporal organization while leaving their domain-specific functional contributions open to interpretation.

The present study compared Algebraic, Graphical, and Lexical sequences within participants. Each sequence comprised four elements: the first three established a context, and the final element provided either a congruent or an incongruent completion. Algebraic sequences involved operations on monomials, graphical sequences related drawing features to a complete image, and lexical sequences ended with contextually appropriate or anomalous words. Presentation timing, sequence length, and the explicit congruency judgment were shared across domains. The design therefore supported comparison under common procedural demands without isolating representational format from differences in content, perceptual properties, or the relations determining compatibility.

An independent study using the same materials characterized position-related centro-parietal changes within congruent sequences (Yáñez-Ramos et al., 2026). Here, the focus was the temporal organization of the final-element congruency effect. Conventional analyses characterized its amplitude and regional expression. A complementary exploratory analysis estimated participant-specific negative and late-positive area midpoints, their temporal separation, and the amplitude change between them.

The central question was whether domain differences maintained a consistent temporal ordering across the negative and late-positive portions of the congruency effect. This comparison distinguishes two aspects of cross-domain similarity: sensitivity to contextual compatibility and the temporal organization of that sensitivity. It therefore asks not simply whether algebraic evaluation resembles language and image processing, but in what respects that resemblance holds.

## Methods

### Participants

Participants were recruited through convenience sampling at the University of Guadalajara, including students and individuals contacted through personal networks. Participation was voluntary and uncompensated. All participants were native Spanish speakers, had normal or corrected-to-normal vision, and reported no history of neurological or psychiatric disorders. Eligibility required a Full-Scale IQ between 100 and 130, assessed with the WAIS-IV. Knowledge of algebraic operations was assessed using a test of operations with monomials.

The sample size was determined by the available records. Behavioral data were available for 43 participants; one participant did not complete all three experimental domains and was excluded. The remaining 42 participants met the EEG inclusion criterion described below and constituted the final analytic sample. This sample comprised 32 men and 10 women, with a mean age of 20.81 years (*SD* = 1.73, range = 19.04–26.35 years) and a mean Full-Scale IQ of 113.31 (*SD* = 7.52). Thirty-nine participants were right-handed and three were left-handed, as assessed with the Annett Hand Preference Questionnaire (Annett, 1970). The sample was independent of that reported in Yáñez-Ramos et al. (2026).

All participants provided written informed consent. The study was approved by the Ethics Committee of the Institute of Neuroscience, University of Guadalajara (Approval No. ET062017-248), and was conducted in accordance with the Declaration of Helsinki.

### Task and stimuli

Participants performed a visual contextual-congruency task using the same stimulus materials as Yáñez-Ramos et al. (2026). The task comprised four-element sequences in three domains: Algebraic, Graphical, and Lexical. In each domain, the first three elements (A–C) established a context, and the fourth element (D) provided either a congruent or an incongruent completion. The domains shared their presentation structure, timing, and response requirements but differed in the information determining contextual compatibility.

Algebraic sequences consisted of a monomial, an arithmetic operator, a second monomial, and a proposed result. Operations included addition, subtraction, multiplication, and division. The final element was either the correct result or an incorrect result. Graphical sequences presented features of a line drawing across elements A–C, followed by either the corresponding complete drawing or an unrelated drawing (Supplementary Figure S4). Lexical sequences consisted of four Spanish words, with the final word providing either a semantically congruent completion or a semantically anomalous but grammatically well-formed ending. The congruent lexical endings selected for the present experiment had a mean cloze probability of .86, calculated from the item-level norms reported by Yáñez-Ramos et al. (2022).

Within each domain, the final element differed across trials and was not repeated across congruent and incongruent conditions. Each domain comprised 80 experimental trials, with 40 congruent and 40 incongruent endings, divided into four blocks of 20 trials. Participants completed five practice trials per domain before the experimental task. Domain order was counterbalanced across participants using the six possible orders. Within blocks, trials were pseudorandomized so that no more than three trials of the same congruency occurred consecutively.

Stimuli were presented centrally against a black background using PsychoPy on a 22-inch monitor at an approximate viewing distance of 60 cm. Each trial began with four white fixation dots presented for 350 ms, followed by a 650-ms blank interval. Elements A, B, and C were then presented sequentially in white for 350 ms each, separated by 650-ms interstimulus intervals. Element D appeared in yellow for 1200 ms, followed by a 1100-ms blank interval.

Participants judged whether D was congruent or incongruent with the preceding context while it remained on screen. All participants, including those who were left-handed, responded with their right hand, using the index finger on the left mouse button for congruent responses and the middle finger on the right mouse button for incongruent responses. This response mapping was fixed across participants and domains.

### Behavioral analysis

Accuracy was defined by whether participants correctly classified the final element; omissions were scored as incorrect.

Reaction times (RTs) were measured relative to the task-recorded onset of D and analyzed for correct responses only. Responses faster than 300 ms were considered anticipatory and excluded from the RT analysis; no correct responses met this criterion. No upper RT trimming was applied.

Accuracy was analyzed at the trial level using a generalized linear mixed-effects model with a binomial distribution and logit link. Domain, Congruency, and their interaction were included as fixed effects, with participant-specific random intercepts and random slopes for Congruency.

Log-transformed RTs were analyzed using a linear mixed-effects model with the same fixed- and random-effects structure:

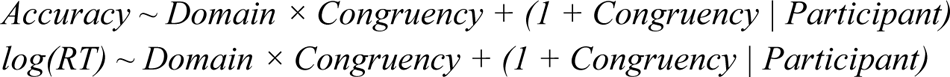

Graphical and congruent were the reference categories in both models.

Significant Domain × Congruency interactions were followed by tests of the congruency effect within each domain, with Holm correction across the three comparisons. Accuracy effects are reported as odds ratios with 95% confidence intervals. RT effects are accompanied by descriptive differences in milliseconds and proportional changes estimated from the log-transformed model.

Both models were reproduced in MATLAB R2023b (Statistics and Machine Learning Toolbox, version 23.2). Accuracy was fitted by maximum likelihood with a Laplace approximation, and log-RT by restricted maximum likelihood (REML). Effects were tested using F-tests with residual degrees of freedom.

### EEG recording and preprocessing

Continuous EEG was recorded using a Neuronic Medicid IV system at a sampling rate of 200 Hz from 11 scalp electrodes positioned according to the International 10–20 System: F3, Fz, F4, C3, Cz, C4, P3, Pz, P4, O1, and O2. Scalp electrodes were referenced to electrically linked electrodes on the left and right earlobes, with the ground electrode placed on the forehead. Two periocular electrodes, positioned lateral to the right eye and below the left eye, were recorded against the same linked-earlobe reference to monitor ocular activity. Electrode impedances were maintained below 10 kΩ. An online 0.1–30 Hz band-pass filter and a 60-Hz notch filter were applied during acquisition. EP Workstation version 1.4.0.0 (Neuronic) was used for viewing and exporting the original EEG recordings. Preprocessing started from the original continuous EEG recordings and was performed in MATLAB using EEGLAB (Delorme & Makeig, 2004). An offline 30-Hz low-pass, zero-phase FIR filter was applied; no additional high-pass filtering was performed. Before epoching, stimulus event latencies were retained as recorded.

Continuous recordings were screened for large-amplitude and abrupt signal artifacts. Intervals were flagged when scalp voltage reached the amplifier saturation range (≥7900 µV), exceeded ±500 µV, or changed by ≥150 µV between consecutive samples. Periocular amplitudes exceeding ±500 µV were also flagged. Flagged intervals were extended by 250 ms before and after the detected artifact.

Epochs were extracted from −200 to 1200 ms relative to the recorded onset of D and baseline-corrected using the −100 to 0 ms interval. Artifact rejection was evaluated from −100 to 1000 ms. Epochs were rejected if any scalp electrode exceeded ±150 µV or showed a peak-to-peak amplitude greater than 100 µV within a 200-ms moving window advanced in 50-ms steps. The same moving-window procedure was applied to the periocular channels using a 150-µV peak-to-peak threshold. Epochs overlapping intervals flagged in the continuous recordings were also rejected.

Only correct-response trials with artifact-free EEG epochs contributed to ERP averages. Participants were required to provide at least 25 valid trials in each of the six Domain × Congruency conditions. All 42 participants met this criterion, and all available valid trials were retained.

### ERP construction and conventional amplitude analysis

ERPs were averaged separately for each participant, domain, and congruency condition. Incongruency difference waves were calculated as Incongruent minus Congruent. Grand averages were obtained by averaging participant-level ERPs, giving each participant equal weight.

ERP magnitude was quantified using mean amplitude rather than peak amplitude (Luck, 2014). Mean amplitudes were calculated within the 200–450-ms and 450–800-ms intervals to characterize the negative and late-positive portions of the congruency effect. Window selection was based on previous research on context-sensitive ERP responses (Gunter et al., 2015; Guthormsen et al., 2016; Kutas & Federmeier, 2011). Amplitudes were averaged within four scalp regions of interest (ROIs): frontal (F3, Fz, F4), central (C3, Cz, C4), parietal (P3, Pz, P4), and occipital (O1, O2).

For each interval, mean amplitudes were analyzed using a repeated-measures ANOVA with Domain, Congruency, and ROI as within-participant factors. Greenhouse–Geisser corrections were applied where appropriate. Statistical inference focused on the main effect of Congruency and its interactions with Domain and ROI. Holm correction was applied jointly across the eight primary tests: Congruency, Domain × Congruency, Congruency × ROI, and Domain × Congruency × ROI in each of the two intervals.

When the corrected Domain × Congruency × ROI interaction was significant, domain effects on the Incongruent-minus-Congruent difference were evaluated separately within each ROI. These four tests were Holm-corrected within each interval. Pairwise domain comparisons were conducted only in ROIs with a significant corrected domain effect, with Holm correction across the three contrasts. Paired effect sizes are reported as Cohen’s dz.

### Individualized temporal and amplitude measures

An exploratory analysis characterized the relative timing and amplitude of the negative and late-positive portions of the incongruency response. Measures were extracted from participant-level Incongruent-minus-Congruent waveforms averaged over a centro-parietal ROI comprising C3, Cz, C4, P3, Pz, and P4. This ROI was selected based on the literature on context-sensitive ERP activity (Kutas & Federmeier, 2011).

A repeated split-half cross-fitting procedure separated latency localization from amplitude measurement. For each participant and domain, Congruent and Incongruent trials were independently divided into two approximately equal halves. Difference waves from one half were used to localize the negative and late-positive portions of the response, and the complementary half was used to measure amplitude at those latencies. The roles of the halves were then reversed. This procedure was repeated 1,000 times using a fixed pseudorandom seed.

Phase timing was quantified from the Incongruent-minus-Congruent difference waveforms using 50% fractional-area latency (FAL50), defined as the time point dividing the phase-specific area within the measurement interval into two equal portions (Kappenman et al., 2021; Kiesel et al., 2008; Luck, 2014). FAL50 was interpreted as the midpoint of the measured area rather than as an estimate of response onset. Negative-going activity was evaluated within 200–450 ms. Positive-going activity was evaluated from the later of 450 ms or 50 ms after the negative FAL50 through 900 ms. The wider positive-phase interval was used to include more of the late-positive response when estimating its cumulative area. Area was calculated using trapezoidal integration, and FAL50 was estimated by linear interpolation between the adjacent samples surrounding the 50% cumulative-area point.

For fractional-area estimation, activity of the opposite polarity was set to zero: negative area was calculated from the negative portion of the difference waveform, and positive area from its positive portion. A phase-specific FAL50 was undefined when the corresponding integrated area was zero or non-finite. A complete biphasic localization was considered valid when both FAL50 estimates were available and the late-positive FAL50 occurred after the negative FAL50.

Local amplitude was measured in the complementary data half within ±50 ms of the negative FAL50 and ±75 ms of the late-positive FAL50. Three additional measures summarized the relationship between these estimates. Swing amplitude was calculated as late-positive minus negative local amplitude. Negative-to-positive transition time was defined as the interval between the two FAL50 estimates. Rise rate was calculated as swing amplitude divided by negative-to-positive transition time and expressed in µV/ms. These measures describe the recorded waveform (Figure 2A); FAL50 does not identify response onset, and rise rate does not represent a general measure of cognitive processing speed.

Within each split-half repetition, local amplitude estimates were averaged across valid reciprocal directions; when only one direction was valid, its estimates were retained. Phase-specific FAL50 latencies were averaged across available localization estimates. Swing amplitude was calculated as the difference between the combined late-positive and negative local amplitudes. Repetitions with no valid measurement direction were excluded. For each participant and domain, local amplitudes and swing amplitude were averaged across usable repetitions, whereas FAL50 latencies, negative-to-positive transition time, and rise rate were summarized using the median.

### Statistical analysis of individualized measures

Domain effects were tested separately for seven measures: negative local amplitude, late-positive local amplitude, negative FAL50, late-positive FAL50, swing amplitude, negative-to-positive transition time, and rise rate. Each measure was analyzed using a linear mixed-effects model with Domain as a fixed effect and participant as a random intercept:

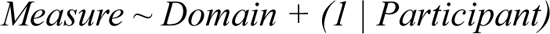

Morphology models were reproduced in MATLAB R2023b (Statistics and Machine Learning Toolbox, version 23.2) using restricted maximum likelihood. Domain effects were tested with MATLAB’s anova function using Satterthwaite degrees of freedom. The seven measures were interpreted jointly as related descriptors of the waveform. The seven *p* values were corrected jointly using the Holm procedure. For measures with a significant corrected domain effect, paired comparisons were conducted between Graphical and Algebraic, Lexical and Algebraic, and Lexical and Graphical conditions. These three comparisons were Holm-corrected within each measure, and paired effect sizes are reported as Cohen’s *d*z.

Permutation-based analyses provided a complementary assessment of the domain effects using 10,000 permutations. Domain labels were permuted within participants for tests, and participant-level sign-flip permutations were used for pairwise contrasts. Permutation *p* values were subjected to the same multiplicity corrections as the corresponding model-based analyses.

### Supplementary analyses and visualization

Supplementary scalp maps depict negative area integrated over 200–450 ms and positive area integrated over 450–800 ms at each electrode from the Incongruent-minus-Congruent waveforms (Supplementary Figure S1). Each map was scaled independently to emphasize spatial distribution rather than between-domain magnitude differences. These maps were descriptive and were not used for source-level inference.

Grand-average ERPs for congruent and incongruent endings, together with their difference waveforms, are shown separately by domain and scalp region in Supplementary Figure S2. Exploratory analyses of sex-related variation in the 200–450-ms incongruency effect are reported in Supplementary Table S4, with descriptive difference waveforms shown in Supplementary Figure S3.

## Results

### Behavioral performance

Accuracy was high across conditions, ranging from 92.9% to 98.0%. The congruency effect varied across domains, as indicated by a Domain × Congruency interaction, *F*(2, 10074) = 9.22, *p* < .001. In the Algebraic domain, accuracy was higher for incongruent than congruent trials (97.6% vs. 92.9%; OR = 3.69, 95% CI [2.48, 5.50], Holm-adjusted *p* < .001). No congruency effect was detected for Graphical trials (97.2% vs. 97.1%; OR = 1.21, 95% CI [0.78, 1.88], Holm-adjusted *p* = .395) or Lexical trials (98.0% vs. 97.7%; OR = 1.41, 95% CI [0.86, 2.33], Holm-adjusted *p* = .353).

The congruency effect on RT also varied across domains, as indicated by a Domain × Congruency interaction, *F*(2, 9746) = 48.19, *p* < .001. Responses were slower to incongruent than congruent endings in all three domains (all Holm-adjusted *ps* < .001). In the Algebraic domain, mean RT increased from 816.2 to 859.5 ms (descriptive difference = 43.3 ms; model-estimated increase = 6.97%). In the Graphical domain, mean RT increased from 792.3 to 829.6 ms (37.4 ms; model-estimated increase = 5.22%). In the Lexical domain, mean RT increased from 839.7 to 953.6 ms (113.9 ms; model-estimated increase = 14.99%). The largest descriptive RT cost occurred in the Lexical domain.

### Conventional ERP amplitude analyses

The ERP dataset included 9,521 valid trials from 42 participants, representing 94.5% of the 10,080 experimental trials. Participant-level Domain × Congruency cells contained 26–40 valid trials (*M* = 37.8, median = 38). Condition-specific distributions of retained ERP trials are summarized in Supplementary Table S5. Grand-average Incongruent-minus-Congruent waveforms showed a negative-going deflection during 200–450 ms followed by a later positive-going shift, with variation across domains in magnitude and regional expression (Figure 1A). The underlying congruent and incongruent ERPs and their difference waveforms are shown for each domain and scalp region in Supplementary Figure S2.

**Figure 1.**
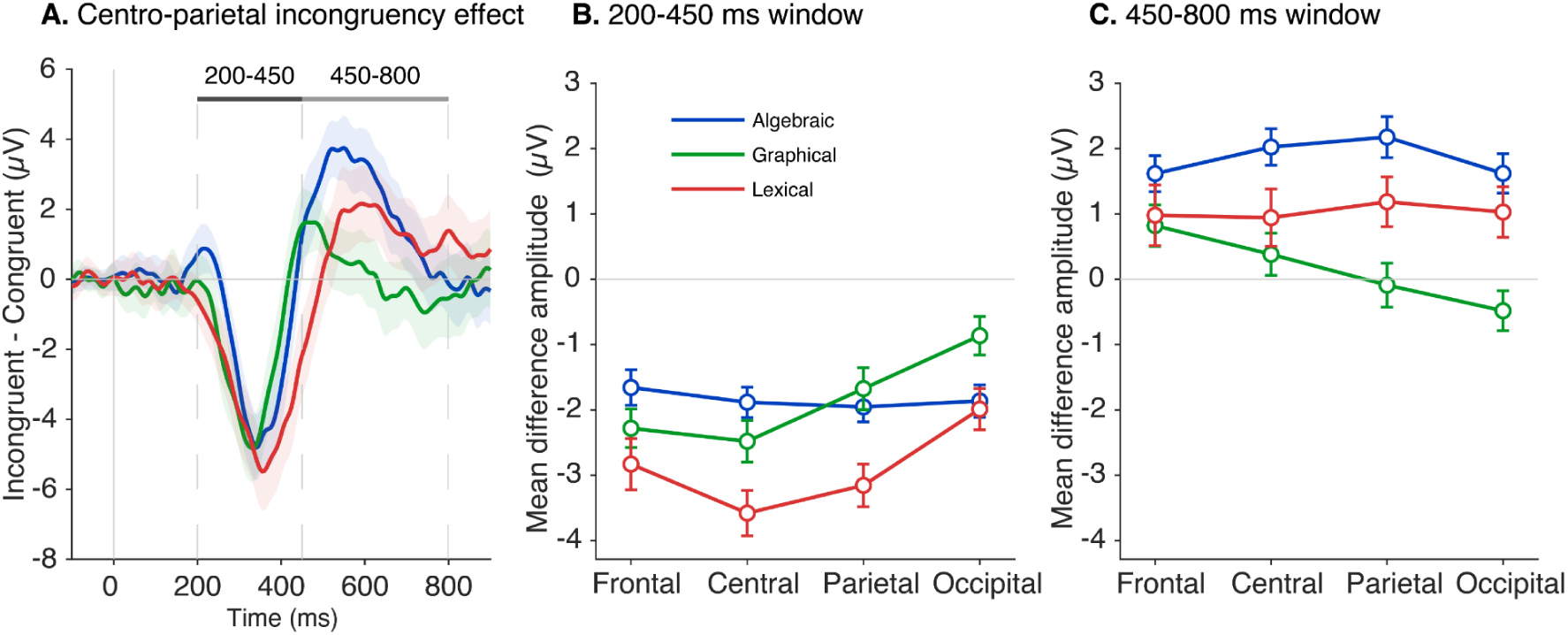
Conventional ERP incongruency effects across domains. **A.** Grand-average Incongruent-minus-Congruent difference waveforms for Algebraic, Graphical, and Lexical sequences, averaged over the centro-parietal electrodes C3, Cz, C4, P3, Pz, and P4. Shaded bands indicate pointwise 95% confidence intervals across participants. Horizontal indicators mark the 200–450-ms negative and 450–800-ms late-positive analysis intervals. **B.** Mean Incongruent-minus-Congruent amplitude across frontal, central, parietal, and occipital regions during 200–450 ms. **C.** Corresponding regional profile during 450–800 ms. Error bars in B and C show Cousineau–Morey corrected within-participant SEM across the 12 Domain × ROI repeated-measures conditions. N = 42. Blue indicates Algebraic, green indicates Graphical, and red indicates Lexical sequences.

The *p* values reported below for the ERP analyses are Holm-adjusted. Greenhouse–Geisser corrections were additionally applied to repeated-measures tests where appropriate. Omnibus ANOVA results for both analysis intervals are reported in Supplementary Table S1.

### Negative interval: 200–450 ms

Averaged across domains and scalp regions, incongruent endings elicited more negative amplitudes than congruent endings, *F*(1, 41) = 71.01, Holm-adjusted *p* < .001. The Domain × Congruency interaction did not survive correction across the eight primary tests, *F*(2, 82) = 3.99, Holm-adjusted *p* = .059. Congruency interacted with ROI, *F*(3, 123) = 19.07, Holm-adjusted *p* < .001, and this spatial modulation was further qualified by a Domain × Congruency × ROI interaction, *F*(6, 246) = 6.99, Holm-adjusted *p* = .001.

Follow-up analyses of the Incongruent-minus-Congruent difference amplitudes identified significant Domain effects over central (Holm-adjusted *p* = .024) and parietal regions (Holm-adjusted *p* = .029), but not over frontal or occipital regions. Centrally, the Lexical effect was more negative than the Algebraic effect (Lexical − Algebraic = −1.70 µV, *d*z = −0.56, Holm-adjusted *p* = .003); the remaining pairwise comparisons were not significant after correction. Parietally, the Lexical effect was more negative than both the Algebraic effect (−1.20 µV, *d*z = −0.42, Holm-adjusted *p* = .028) and the Graphical effect (−1.48 µV, *d*z = −0.40, Holm-adjusted *p* = .028). Thus, domain-related differences during the negative interval were concentrated over central and parietal scalp regions, with the Lexical condition showing the larger negative incongruency effect. The regional amplitude profiles and corresponding follow-up comparisons are presented in Figure 1B and Supplementary Table S2, respectively.

### Late-positive interval: 450–800 ms

The later interval showed an overall Congruency effect, *F*(1, 41) = 20.55, Holm-adjusted *p* < .001, and a Domain × Congruency interaction, *F*(2, 82) = 5.43, Holm-adjusted *p* = .030. The Congruency × ROI interaction did not survive correction, *F*(3, 123) = 2.71, Holm-adjusted *p* = .080. However, the Domain × Congruency × ROI interaction was significant, *F*(6, 246) = 6.44, Holm-adjusted *p* = .001. Follow-up Domain effects were significant over parietal (Holm-adjusted *p* = .003) and occipital regions (Holm-adjusted *p* = .003), but not over frontal or central regions. Parietally, the Graphical effect was smaller than the Algebraic effect (Graphical − Algebraic = −2.27 µV, *d*z = −0.84,

Holm-adjusted *p* < .001). Neither of the remaining parietal pairwise comparisons survived correction. Occipitally, the Graphical effect was smaller than the Algebraic effect (−2.10 µV, *d*z = −0.86, Holm-adjusted *p* < .001) and smaller than the Lexical effect (Lexical − Graphical = 1.51 µV, *d*z = 0.41, Holm-adjusted *p* = .022). Algebraic and Lexical effects did not differ significantly. The regional amplitude profiles and follow-up comparisons are presented in Figure 1C and Supplementary Table S2, respectively.

Overall, the conventional amplitude analysis revealed a biphasic incongruency effect whose domain-dependent expression varied with scalp region. During the negative interval, the clearest between-domain differences were centro-parietal and reflected a larger Lexical effect. During the late-positive interval, the clearest differences were posterior and reflected a reduced Graphical effect, particularly relative to Algebraic sequences. The spatial distributions of the incongruency effects across domains are illustrated in Supplementary Figure S1.

Exploratory sex-related analyses did not identify any effects surviving Holm correction (Supplementary Table S4; Supplementary Figure S3).

### Individualized timing and amplitude

The exploratory individualized analysis included all 126 participant × domain cells. Across cells, at least one localization/measurement direction was usable in a median of 100% of the 1,000 split-half repetitions, and both reciprocal directions were usable in a median of 98.2% of repetitions. Four cells had fewer than 90% usable repetitions; no cells were excluded on this basis.

Descriptive values below are medians, whereas pairwise contrasts are expressed as mean differences. Individualized timing and amplitude measures are summarized in Supplementary Table S3, with their temporal relationships illustrated in Figure 2B–E.

**Figure 2.**
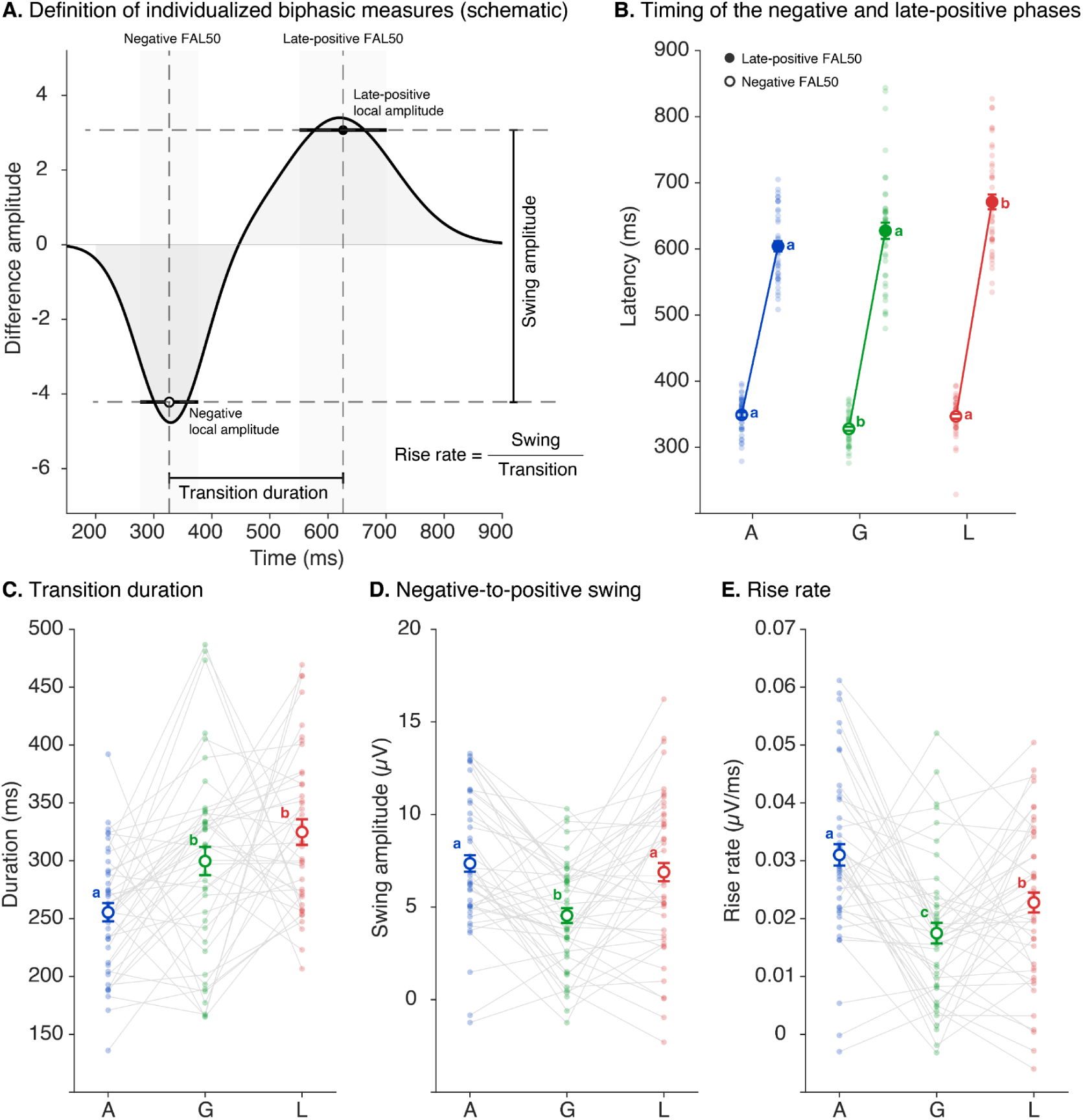
Individualized temporal and amplitude characteristics of the biphasic incongruency response. **A.** Schematic illustration of the individualized measures. Negative FAL50 was defined as the 50% fractional-area latency of negative-going activity within 200–450 ms. Late-positive FAL50 was calculated from positive-going activity between the later of 450 ms or 50 ms after negative FAL50 and 900 ms. Negative and late-positive local amplitudes were measured within ±50 ms and ±75 ms of their respective FAL50 estimates using independent trial halves. Transition duration was defined as late-positive FAL50 minus negative FAL50, swing amplitude as late-positive minus negative local amplitude, and rise rate as swing amplitude divided by transition duration. The waveform in this panel is schematic and does not represent empirical data. **B.** Participant-level negative and late-positive FAL50 estimates across domains. Open summary markers indicate negative FAL50 and filled summary markers indicate late-positive FAL50. **C.** Transition duration between the two FAL50 estimates. **D.** Negative-to-positive swing amplitude. **E.** Rise rate. In B–E, small points represent participant-level observations and large markers represent group means with Cousineau–Morey corrected within-participant SEM. Participant trajectories across domains are shown in C–E; in B, colored lines connect the two group-level FAL50 estimates within each domain.. Different letters indicate significant Holm-corrected pairwise domain differences following a significant omnibus Domain effect. In B, letter assignments are evaluated separately for negative and late-positive FAL50. Conditions sharing a letter did not differ significantly. A = Algebraic; G = Graphical; L = Lexical.

#### Timing of the negative and late-positive phases

Negative-phase FAL50 varied across domains, F(2, 82) = 10.55, Holm-adjusted p < .001 (Figure 2B). It occurred earlier for Graphical sequences (median = 330.6 ms) than for Algebraic (354.3 ms) or Lexical sequences (351.6 ms). The Graphical–Algebraic mean difference was −21.2 ms (*d*z = −0.65, Holm-adjusted *p* < .001), and the Lexical–Graphical difference was 18.9 ms (*d*z = 0.67, Holm-adjusted *p* < .001). Algebraic and Lexical sequences did not differ significantly.

Late-positive FAL50 also varied across domains, *F*(2, 82) = 10.26, Holm-adjusted *p* < .001. Median values were 599.6 ms for Algebraic, 635.6 ms for Graphical, and 661.9 ms for Lexical sequences. Late-positive FAL50 occurred later for Lexical than Algebraic sequences (mean difference = 66.9 ms, *d*z = 0.85, Holm-adjusted *p* < .001) and later for Lexical than Graphical sequences (43.6 ms, *d*z = 0.37, Holm-adjusted *p* = .041). The Graphical–Algebraic comparison was not significant. The interval between negative and late-positive FAL50 differed across domains, *F*(2, 82) = 11.05, Holm-adjusted *p* < .001 (Figure 2C). Median negative-to-positive transition times were 255.8 ms for Algebraic, 311.6 ms for Graphical, and 315.9 ms for Lexical sequences. Negative-to-positive transition time was longer for Graphical than Algebraic sequences (mean difference = 44.3 ms, *d*z = 0.48, Holm-adjusted *p* = .007) and for Lexical than Algebraic sequences (69.3 ms, *d*z = 0.88, Holm-adjusted *p* < .001). Graphical and Lexical sequences did not differ significantly.

Together, these results indicate distinct temporal progressions across domains. Graphical sequences showed the earliest negative-area midpoint, Algebraic sequences showed the shortest interval between the negative and late-positive phase midpoints, and Lexical sequences showed the latest late-positive area midpoint.

#### Local amplitudes and between-phase measures

No Domain effect was detected for negative local amplitude, *F*(2, 82) = 0.31, Holm-adjusted *p* = .733. Median negative local amplitudes were −4.41 µV for Algebraic, −3.82 µV for Graphical, and −4.79 µV for Lexical sequences.

Late-positive local amplitude varied across domains, *F*(2, 82) = 6.59, Holm-adjusted *p* = .004. Median amplitudes were 3.01 µV for Algebraic, 0.83 µV for Graphical, and 1.91 µV for Lexical sequences. Graphical amplitude was smaller than Algebraic amplitude (Graphical − Algebraic = −2.82 µV, *d*z = −0.76, Holm-adjusted *p* < .001); neither of the remaining pairwise comparisons survived correction. Swing amplitude also varied across domains, *F*(2, 82) = 11.35, Holm-adjusted *p* < .001 (Figure 2D). Median swing values were 6.79 µV for Algebraic, 4.30 µV for Graphical, and 6.53 µV for Lexical sequences. Graphical sequences showed a smaller swing than Algebraic sequences (Graphical − Algebraic = −2.82 µV, *d*z = −0.76, Holm-adjusted *p* < .001) and Lexical sequences (Lexical − Graphical = 2.35 µV, *d*z = 0.57, Holm-adjusted *p* = .001). Algebraic and Lexical sequences did not differ significantly.

Rise rate differed across domains, *F*(2, 82) = 14.56, Holm-adjusted *p* < .001 (Figure 2E). Median rise rates were 0.0297 µV/ms for Algebraic, 0.0231 µV/ms for Lexical, and 0.0167 µV/ms for Graphical sequences. All three pairwise comparisons survived correction: Graphical versus Algebraic (*d*z = −0.80, Holm-adjusted *p* < .001), Lexical versus Algebraic (*d*z = −0.50, Holm-adjusted *p* = .004), and Lexical versus Graphical (*d*z = 0.34, Holm-adjusted *p* = .036).

All six Domain effects that survived Holm correction in the primary analysis were also supported by the corresponding within-participant permutation tests after correction. Complete model-based and permutation results are provided in Supplementary Table S3.

## Discussion

The present findings distinguish shared contextual sensitivity from shared temporal organization. Algebraic, Graphical, and Lexical sequences elicited broadly negative-to-positive congruency effects, but the temporal separation between negative and late-positive area midpoints differed across domains. Graphical sequences showed earlier negative-area midpoints, Lexical sequences showed later positive-area midpoints, and Algebraic sequences showed a shorter interval between the two measures than either comparison domain. The Algebraic profile was therefore distinguished by this shorter temporal separation, rather than by a uniformly earlier ERP response.

The conventional analyses established the electrophysiological context for this finding. Lexical sequences produced larger negative-window effects over central and parietal regions, whereas Graphical sequences showed smaller late-window effects posteriorly. Similar overall morphology therefore did not imply equivalent amplitude or regional expression. These differences are consistent with evidence that mathematical information can engage context-sensitive processing without reproducing every feature of language-related ERPs. Dickson et al. (2018) demonstrated that operand format influenced the expression of N400 and P300 congruency effects during multiplication verification. Deng et al. (2025) subsequently found N400 repetition effects across numerical tasks, while distinguishing these effects from the activity associated with evaluating numerical answers. Accordingly, the present results support a comparison of contextual sensitivity without requiring identical component interpretations across domains.

The temporal analysis extends this comparison beyond effect presence and magnitude. Examining only the negative portion would identify Graphical sequences as earlier than the other domains; examining only the late-positive portion would instead identify Lexical sequences as later than the other domains. Neither measurement alone captures the complete ordering. Recent comparisons likewise suggest that cross-domain convergence can depend on which aspect of the response is examined: Lebedkin et al. (2026), for example, observed semantic-anomaly effects across symbolic arithmetic, verbal arithmetic, and factual statements, but different patterns of late positivity to structural anomalies. The present study addresses a complementary distinction: even when grand-average congruency effects have broadly similar morphology, their negative and positive area midpoints need not maintain the same relative timing. The significant Domain effect on the negative-to-positive transition time provides a direct test of differences in the temporal separation between the two area midpoints, complementing the separate negative- and late-positive latency comparisons.

For mathematical cognition, this finding extends the comparison to operations involving monomials rather than numerical expressions alone. Participants evaluated a proposed result against an expression containing numerical and literal terms and a specified operation. One possible explanation for the shorter Algebraic negative-to-positive transition time and its earlier late-positive FAL50 relative to Lexical sequences is that participants could prepare a candidate result before the final element appeared, allowing subsequent evaluation against an already available solution. This possibility concerns how processing is distributed before and after the completion item, rather than greater general efficiency in algebra. It is not established by the present data: the lexical contexts were also highly constraining, and the graphical materials supported an intended completion. Under this hypothesis, the tasks may differ in what participants prepare and how they evaluate the final element, rather than in predictability alone.

The Graphical condition is informative because it extends the comparison beyond mathematical and linguistic expressions. Here, compatibility concerned the relation between previously presented drawing features and a complete object. Graphical sequences showed an earlier negative-area midpoint than both comparison domains. Their late-positive midpoint was also earlier than the Lexical midpoint, but did not differ significantly from the Algebraic midpoint. This makes it inappropriate to describe graphical evaluation as generally faster on the basis of the negative measure. Conversely, the longer interval relative to Algebraic sequences does not establish slower object recognition or a prolonged integration stage. FAL50 summarizes the temporal distribution of activity within a specified interval; it does not identify when recognition, mismatch detection, or integration begins or ends. The informative observation is the relative configuration of the measured effects, rather than a ranking of overall processing speed.

These findings are relevant to accounts that distinguish context-sensitive access to information from its subsequent use in comprehension. Retrieval–Integration theory relates N400 and P600 activity to interacting retrieval and integration processes (Brouwer et al., 2017), whereas Federmeier (2022) distinguishes meaning activation from additional operations that select and reshape information for current goals. An alternative computational perspective models language N400 and P600 effects as consequences of prediction-error-driven learning, with responses shaped by contextual expectancy and experience (Fitz & Chang, 2019). The present study does not adjudicate among these accounts, test learning-related changes, or establish that equivalent processes are engaged across domains.

Instead, it shows why cross-domain comparisons should consider relationships among effects. Importantly, a change in between-domain latency ordering does not demonstrate independence between successive processes. Aurnhammer et al. (2024) reported within-trial N400–P600 amplitude coupling; our between-domain comparison of area midpoints neither tests nor contradicts that form of coupling.

The present findings also complement an independent study using the same materials, which characterized position-related centro-parietal activity within congruent sequences (Yáñez-Ramos et al., 2026). That study concerned how responses changed as contextual information accumulated and the sequence reached task-relevant completion. The current study instead examines how compatibility with that context is expressed at the final element. Together, the studies motivate distinguishing the development of contextual support from the evaluation of a completion, without assuming that similarities in one necessarily extend to the other. Because the samples were independent, the relationship between these two aspects of processing remains a question for direct investigation.

Amplitude and behavioral findings further delimit the temporal interpretation. The larger Lexical negative-window effects were not accompanied by a detectable domain effect on individualized negative local amplitude. These measures summarize different aspects of the waveform, and the latter result establishes neither amplitude equivalence nor independence of latency estimates from waveform shape. Rise rate integrates swing amplitude and temporal separation into a single measure of the waveform’s amplitude–time relationship. It was interpreted alongside its constituent amplitude and latency estimates. Behaviorally, incongruency slowed responses in all domains, with the largest descriptive cost in the Lexical condition. Accuracy showed a different pattern: in Algebraic sequences, incongruent endings were classified more accurately than congruent endings, despite eliciting slower responses. This dissociation suggests that response criteria or stimulus-specific difficulty may have contributed to the behavioral effects. These behavioral patterns did not consistently mirror the ERP measures. The combined findings therefore provide no single ordering of the tasks from easiest to hardest or fastest to slowest, but they do not exclude contributions from decision difficulty or response preparation.

Several features of the design constrain the explanation of the domain differences. Shared timing, sequence length, and response requirements provided a common procedural framework, but the domains differed in visual properties, contextual relations, and the information required for a correct judgment. Moreover, final elements were not repeated across congruent and incongruent conditions, so difference waves do not eliminate all potential item-related contributions. The findings therefore concern these domain-specific tasks, not an isolated manipulation of representational format. All tasks also required an immediate congruency judgment, with fixed button and finger assignments. The later activity may consequently include decision and response-related contributions. Convenience sampling and the restriction to a Full-Scale IQ of 100-130 limit generalization beyond young, highly educated adults with adequate algebraic knowledge.

The temporal analysis also remains exploratory. Cross-fitting separated latency localization from amplitude measurement, and permutation analyses supported the model-based domain effects, but neither provides independent validation of the selected measures. FAL50 remains dependent on the measurement interval and the activity contributing to its area, a consideration particularly relevant to the relatively small Graphical late-positive response. More generally, overlapping activity and task demands can shape the apparent negative-to-positive pattern, as demonstrated in language research by Delogu et al. (2025). The measured portions should therefore not be equated with isolated N400 and P600 processes. The 11-electrode montage also restricts spatial sampling; differences in scalp distribution cannot be interpreted as evidence for distinct underlying neural generators (Keil et al., 2014).

A targeted next step would manipulate the opportunity to prepare a completion before its presentation, rather than simply adding further domains. Varying the interval after the final context element, while assessing contextual constraint within each domain, could test whether the shorter Algebraic negative-to-positive transition time depends on advance preparation of a candidate result. Delaying the response and counterbalancing response assignments would help separate this possibility from action-related contributions. Prospectively specified temporal measures would then establish whether the present ordering replicates. Such a design would move from describing domain differences toward explaining which properties of contextual evaluation produce them.

## Conclusion

Contextual congruency effects across algebraic, graphical, and lexical sequences showed different temporal profiles despite broadly similar negative-to-positive morphology. Graphical sequences had earlier negative-area midpoints, lexical sequences had later positive-area midpoints, and algebraic sequences showed a shorter interval between the two measures than either comparison domain.

Algebraic evaluation was therefore distinguished by a shorter temporal separation between ERP features, rather than by a uniformly earlier response. These findings refine cross-domain comparisons by distinguishing sensitivity to contextual compatibility from the temporal organization of its electrophysiological expression. Shared contextual sensitivity can coexist with different temporal profiles.

## Data Availability Statement

Analysis code and de-identified derived data supporting the reported analyses will be made available to editors and reviewers through a private repository during peer review. These materials will be made publicly available upon publication. Access to the original EEG and behavioral recordings will remain subject to the original informed-consent documentation and institutional ethics requirements.

## Author Contributions

MGYR: Conceptualization, Methodology, Investigation, Data Curation, Formal Analysis, Software, Visualization, Writing-Original Draft, Writing-Review & Editing, and Project Administration.

DZER: Conceptualization, Methodology, Writing-Review & Editing, Supervision, and Project Administration.

AAGG: Conceptualization, Writing-Review & Editing, Supervision, and Project Administration.

## Acknowledgments

We thank Sergio Meneses for discussions about the study design and data analysis, Julio Varela for discussions about stimuli, and Laura Barragan for her support and constructive comments on the project.

## Funding Information

This research received no external funding.

## Supplementary materials

### Supplementary figures

**Supplementary Figure S1.**
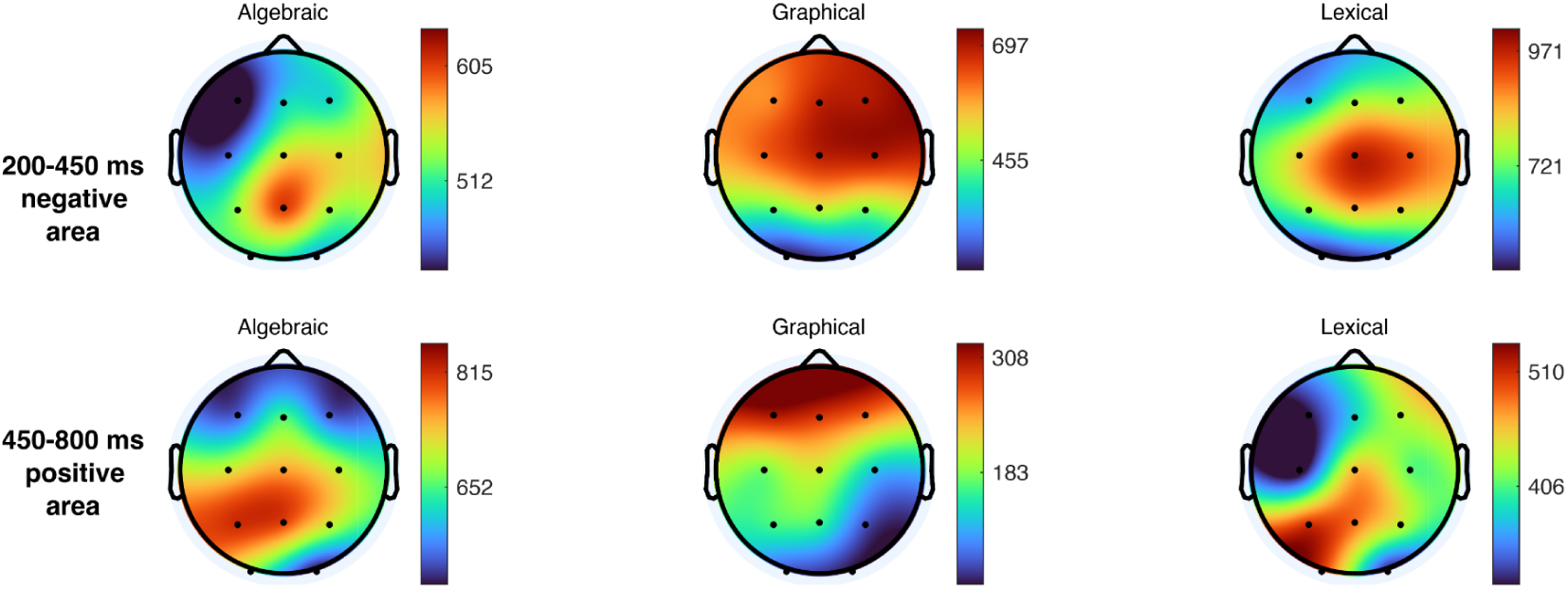
Polarity-specific scalp distribution of the incongruency effect across domains. Scalp maps show polarity-specific area (µV·ms) calculated from the Incongruent-minus-Congruent difference waveform for Algebraic, Graphical, and Lexical sequences. The upper row shows negative area integrated over 200–450 ms, and the lower row shows positive area integrated over 450–800 ms. Each map is independently scaled from its minimum to maximum value to emphasize scalp distribution rather than between-domain magnitude differences; color values should therefore not be compared quantitatively across panels. Maps are descriptive and are not intended as source-localization estimates.

**Supplementary Figure S2.**
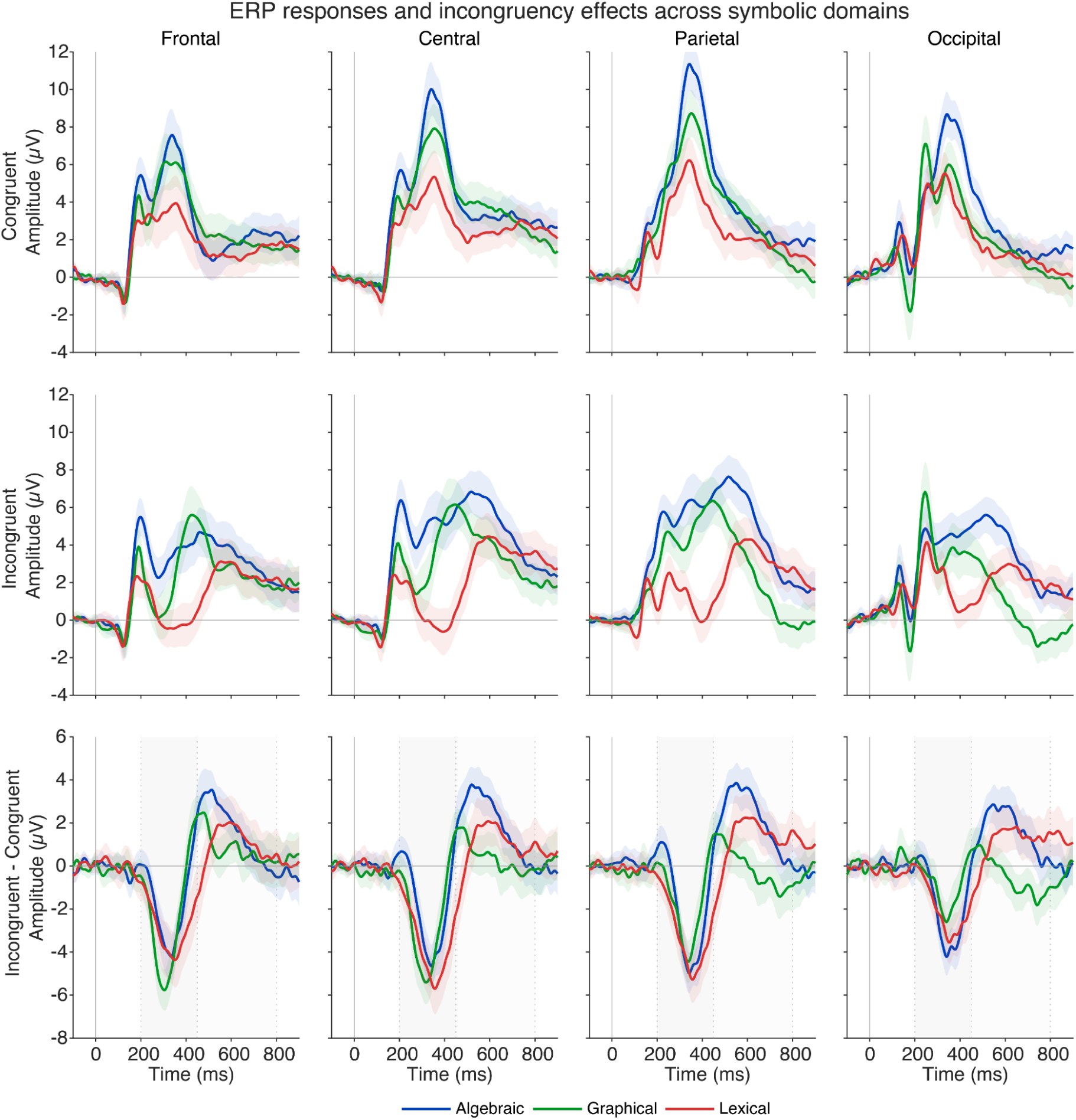
Condition-specific ERP responses and incongruency effects across domains and scalp regions. Grand-average ERPs are shown for congruent endings (top row) and incongruent endings (middle row), with Incongruent-minus-Congruent difference waveforms in the bottom row. Columns correspond to frontal (F3, Fz, F4), central (C3, Cz, C4), parietal (P3, Pz, P4), and occipital (O1, O2) regions. Blue, green, and red lines represent Algebraic, Graphical, and Lexical sequences, respectively. Solid lines show mean waveforms across participants, and shaded bands indicate pointwise 95% confidence intervals across participants (N = 42). Time is expressed relative to the recorded onset of the final sequence element (D; 0 ms), and positive voltages are plotted upward. Dashed vertical lines in the bottom row delimit the 200–450-ms and 450–800-ms conventional analysis intervals. The congruent and incongruent rows share the same amplitude scale; the difference-wave row uses a different scale. The figure provides a descriptive view of the condition-specific responses underlying the incongruency effects; shaded bands do not indicate intervals of statistical significance.

**Supplementary Figure S3.**
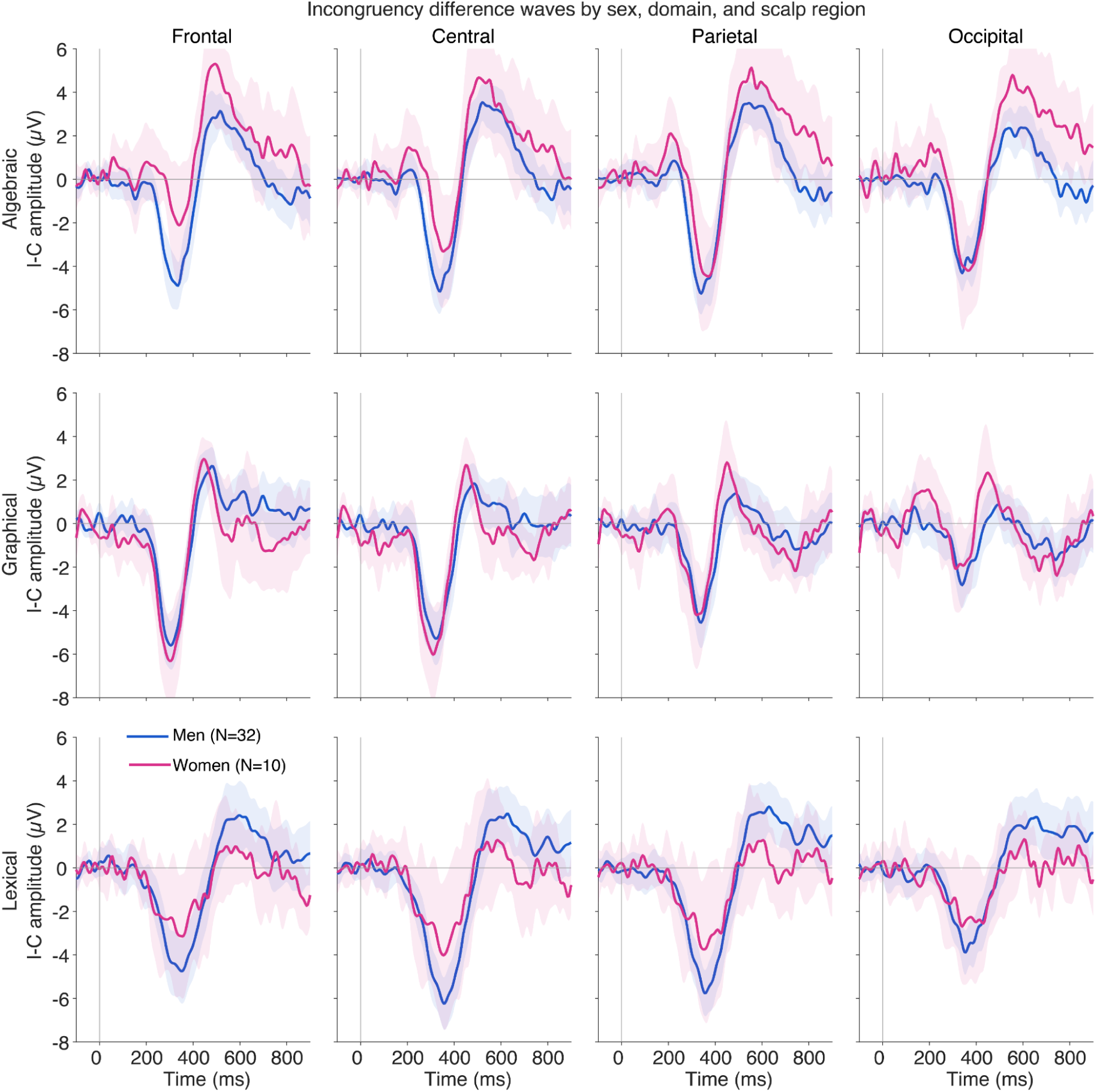
Incongruency-related ERP difference waves by sex, domain, and scalp region. Grand-average difference waveforms (incongruent minus congruent) are shown separately for men (blue, n = 32) and women (magenta, n = 10) across the Algebraic, Graphical, and Lexical domains (rows) and frontal, central, parietal, and occipital scalp regions (columns). Solid lines represent mean ERP difference amplitudes (µV), and shaded bands indicate pointwise 95% confidence intervals across participants within each sex group. Time is expressed in milliseconds relative to the onset of the final stimulus element (0 ms). Positive values indicate greater positivity for incongruent than congruent trials, whereas negative values indicate greater negativity. The figure provides a descriptive visualization of sex-related differences in the temporal and spatial profiles of incongruency responses; no statistical significance is implied by the apparent differences between waveforms.

**Supplementary Figure S4.**
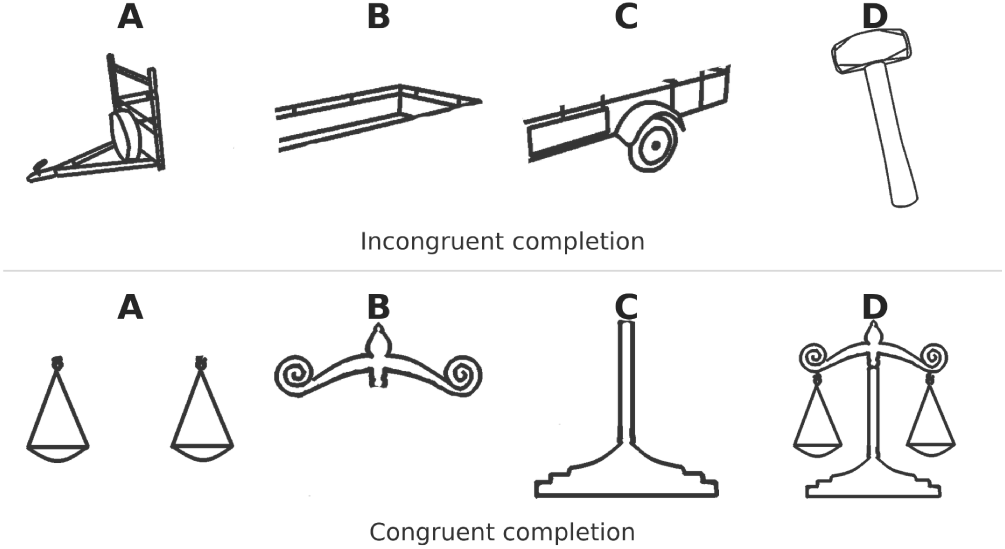
Representative graphical stimulus sequences with congruent and incongruent completions. Two examples of graphical sequences used in the experiment. Elements A–C sequentially presented features of a line drawing, establishing the visual context. Element D displayed either an unrelated object (incongruent completion, upper row) or the corresponding complete drawing (congruent completion, lower row). Stimuli are shown as monochrome line drawings for illustrative purposes.

### Supplementary tables

**Supplementary Table S1.**
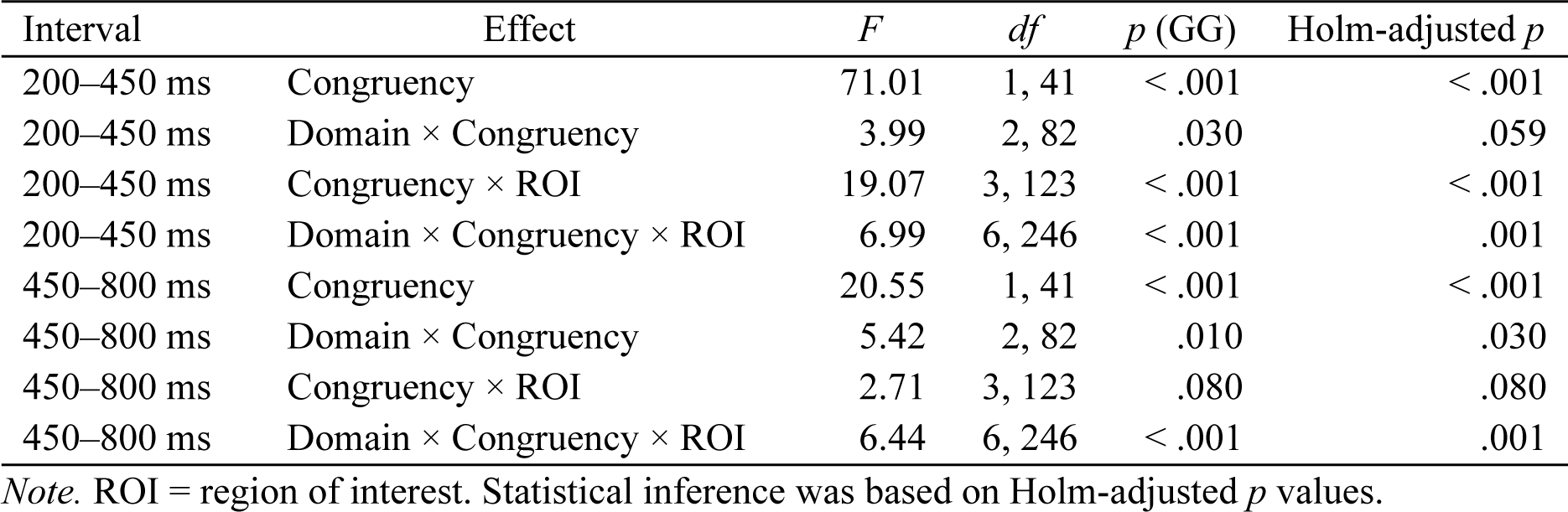
Primary repeated-measures ANOVA tests for conventional ERP amplitudes Holm correction was applied jointly across the eight primary tests: Congruency, Domain × Congruency, Congruency × ROI, and Domain × Congruency × ROI in each of the two analysis intervals. Greenhouse–Geisser-adjusted *p* values are shown where applicable.

| Interval | Effect | *F* | *df* | *p* (GG) | Holm-adjusted *p* |
|---|---|---|---|---|---|
| 200–450 ms | Congruency | 71.01 | 1, 41 | < .001 | < .001 |
| 200–450 ms | Domain × Congruency | 3.99 | 2, 82 | .030 | .059 |
| 200–450 ms | Congruency × ROI | 19.07 | 3, 123 | < .001 | < .001 |
| 200–450 ms | Domain × Congruency × ROI | 6.99 | 6, 246 | < .001 | .001 |
| 450–800 ms | Congruency | 20.55 | 1, 41 | < .001 | < .001 |
| 450–800 ms | Domain × Congruency | 5.42 | 2, 82 | .010 | .030 |
| 450–800 ms | Congruency × ROI | 2.71 | 3, 123 | .080 | .080 |
| 450–800 ms | Domain × Congruency × ROI | 6.44 | 6, 246 | < .001 | .001 |

*Note.* ROI = region of interest. Statistical inference was based on Holm-adjusted *p* values.

**Supplementary Table S2.** Follow-up analyses of domain differences in conventional ERP incongruency effects. **A. Domain effect on Incongruent-minus-Congruent amplitude within each ROI** The four ROI-specific tests were Holm-corrected separately within each analysis interval. **B. Pairwise domain comparisons within ROIs showing a significant corrected Domain effect** Pairwise tests were Holm-corrected across the three domain contrasts within each ROI.

| Interval | ROI | *F* | *p* (GG) | Holm-adjusted *p* |  |  |  |
|---|---|---|---|---|---|---|---|
| 200–450 ms | Frontal | 2.77 | .078 | .078 |  |  |  |
| 200–450 ms | Central | 6.11 | .006 | .024 |  |  |  |
| 200–450 ms | Parietal | 5.43 | .010 | .029 |  |  |  |
| 200–450 ms | Occipital | 3.86 | .031 | .063 |  |  |  |
| 450–800 ms | Frontal | 1.15 | .315 | .315 |  |  |  |
| 450–800 ms | Central | 4.22 | .025 | .0505 |  |  |  |
| 450–800 ms | Parietal | 8.38 | .001 | .003 |  |  |  |
| Interval | ROI | *F* | *p* (GG) | Holm-adjusted *p* |  |  |  |
| 450–800 ms | Occipital | 9.06 | < .001 | .003 |  |  |  |
| **B. Pairwise domain comparisons within ROIs showing a significant corrected Domain effect** |  |  |  |  |  |  |  |
| Pairwise tests were Holm-corrected across the three domain contrasts within each ROI. |  |  |  |  |  |  |  |
| Interval | ROI | Contrast | Mean difference (µV) | 95% CI | *t*(41) | Cohen’s *d<sub>z</sub>* | Holm-adjusted *p* |
| 200–450 | Central | G − A | −0.60 | [−1.40, 0.20] | −1.51 | −0.23 | .141 |
| 200–450 | Central | L − A | −1.70 | [−2.65, −0.75] | −3.60 | −0.56 | .003 |
| 200–450 | Central | L − G | −1.10 | [−2.29, 0.10] | −1.86 | −0.29 | .141 |
| 200–450 | Parietal | G − A | 0.28 | [−0.54, 1.10] | 0.69 | 0.11 | .497 |
| 200–450 | Parietal | L − A | −1.20 | [−2.09, −0.31] | −2.73 | −0.42 | .028 |
| 200–450 | Parietal | L − G | −1.48 | [−2.63, −0.33] | −2.59 | −0.40 | .028 |
| 450–800 | Parietal | G − A | −2.27 | [−3.10, −1.43] | −5.45 | −0.84 | < .001 |
| 450–800 | Parietal | L − A | −0.99 | [−2.18, 0.20] | −1.69 | −0.26 | .104 |
| 450–800 | Parietal | L − G | 1.27 | [−0.01, 2.56] | 2.00 | 0.31 | .104 |
| 450–800 | Occipital | G − A | −2.10 | [−2.86, −1.34] | −5.59 | −0.86 | < .001 |
| 450–800 | Occipital | L − A | −0.59 | [−1.73, 0.55] | −1.05 | −0.16 | .300 |
| 450–800 | Occipital | L − G | 1.51 | [0.37, 2.65] | 2.67 | 0.41 | .021 |

*Note.* A = Algebraic; G = Graphical; L = Lexical. Mean differences refer to Incongruent-minus-Congruent amplitudes.

**Supplementary Table S3.**
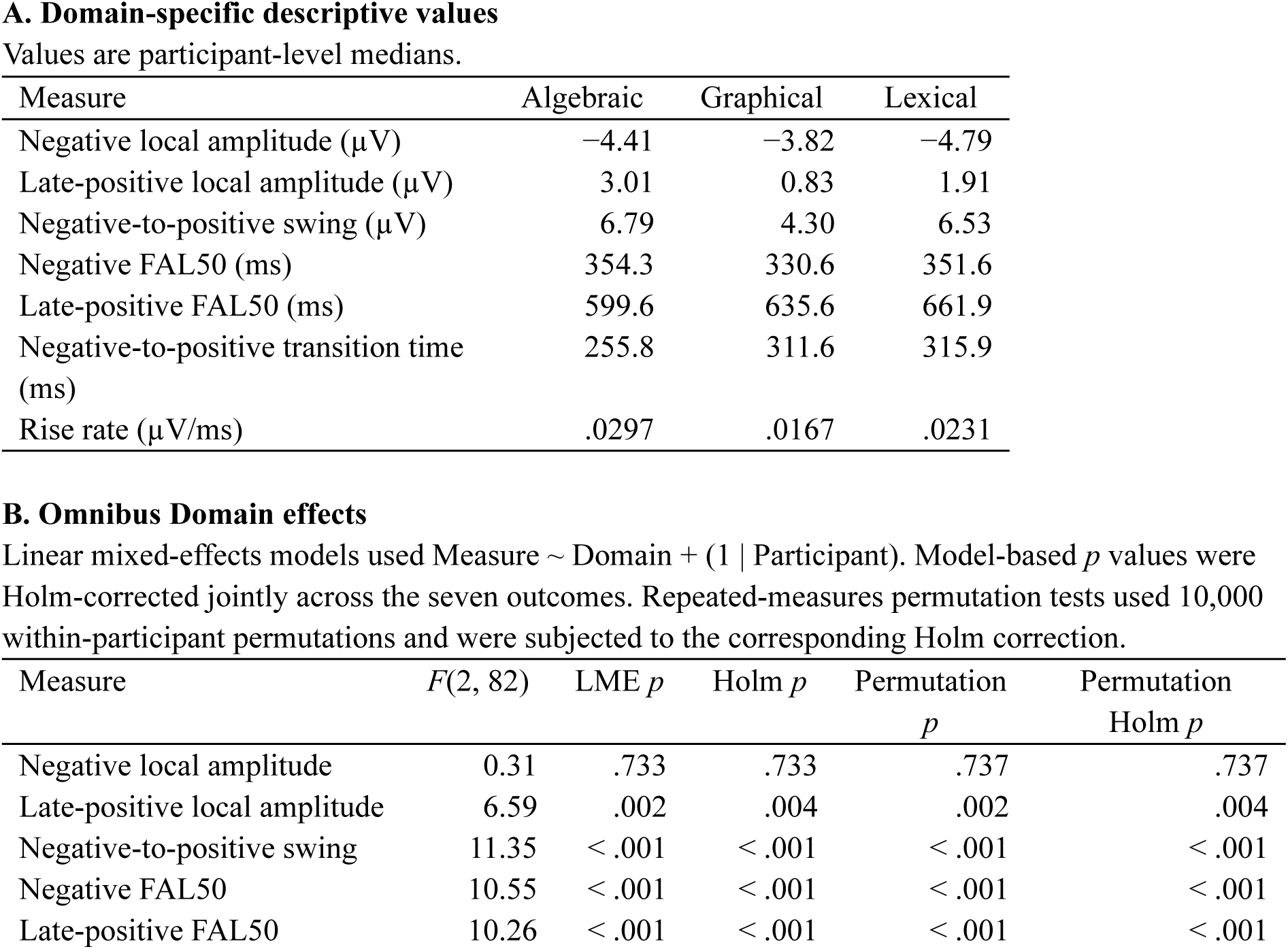
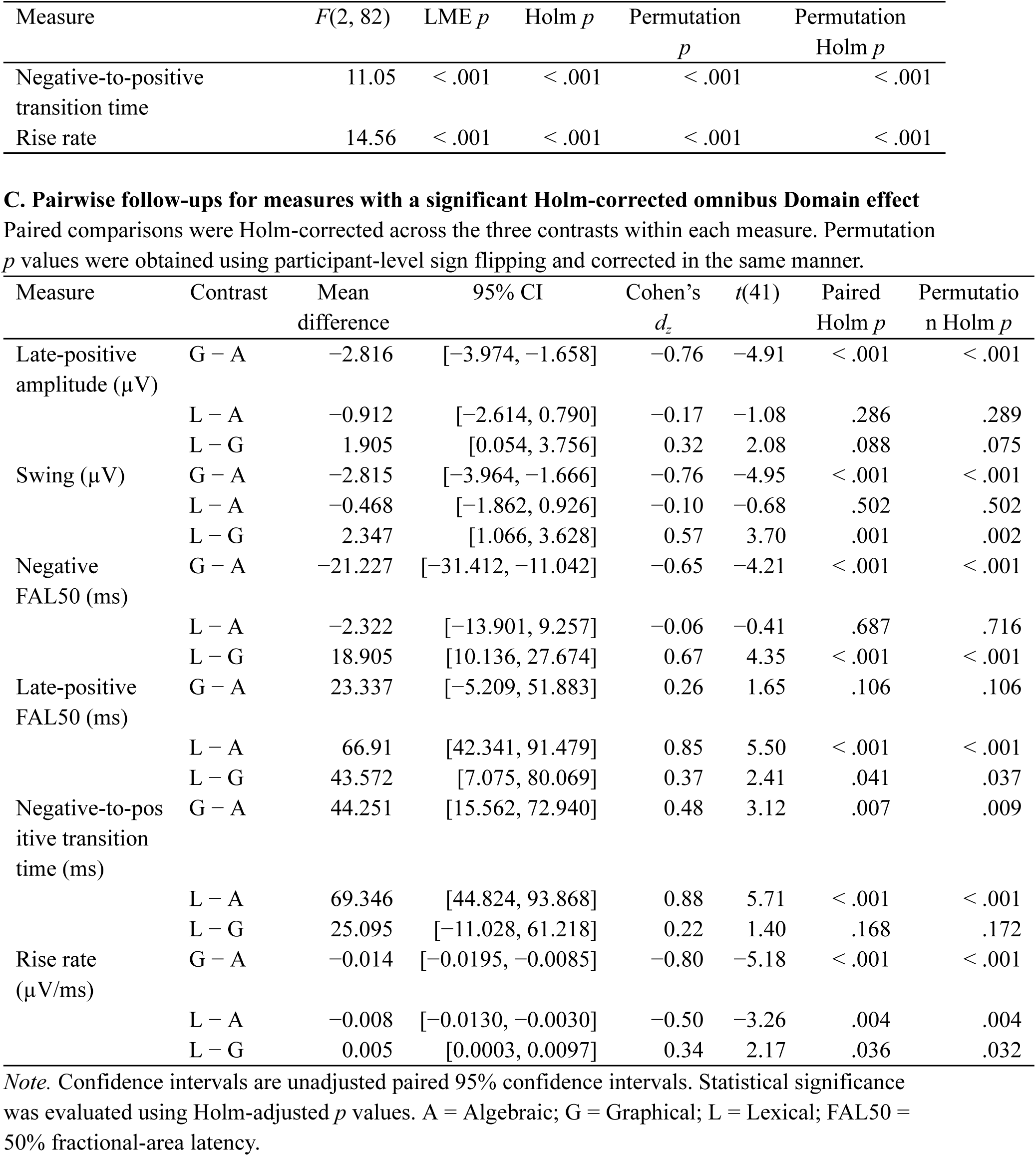
Individualized temporal and amplitude measures of the incongruency response. **A. Domain-specific descriptive values** Values are participant-level medians. **B. Omnibus Domain effects** Linear mixed-effects models used Measure ∼ Domain + (1 | Participant). Model-based *p* values were Holm-corrected jointly across the seven outcomes. Repeated-measures permutation tests used 10,000 within-participant permutations and were subjected to the corresponding Holm correction. **C. Pairwise follow-ups for measures with a significant Holm-corrected omnibus Domain effect** Paired comparisons were Holm-corrected across the three contrasts within each measure. Permutation *p* values were obtained using participant-level sign flipping and corrected in the same manner.

| **A. Domain-specific descriptive values** |  |  |  |  |  |  |  |
| Values are participant-level medians. |  |  |  |  |  |  |  |
| Measure | Algebraic | Graphical | Lexical |  |  |  |  |
|---|---|---|---|---|---|---|---|
| Negative local amplitude (µV) | −4.41 | −3.82 | −4.79 |  |  |  |  |
| Late-positive local amplitude (µV) | 3.01 | 0.83 | 1.91 |  |  |  |  |
| Negative-to-positive swing (µV) | 6.79 | 4.30 | 6.53 |  |  |  |  |
| Negative FAL50 (ms) | 354.3 | 330.6 | 351.6 |  |  |  |  |
| Late-positive FAL50 (ms) | 599.6 | 635.6 | 661.9 |  |  |  |  |
| Negative-to-positive transition time (ms) | 255.8 | 311.6 | 315.9 |  |  |  |  |
| Rise rate (µV/ms) | .0297 | .0167 | .0231 |  |  |  |  |
| **B. Omnibus Domain effects** |  |  |  |  |  |  |  |
| Linear mixed-effects models used Measure ~ Domain + (1 \| Participant). Model-based *p* values were Holm-corrected jointly across the seven outcomes. Repeated-measures permutation tests used 10,000 within-participant permutations and were subjected to the corresponding Holm correction. |  |  |  |  |  |  |  |
| Measure | *F*(2, 82) | LME *p* | Holm *p* | Permutation *p* | Permutation Holm *p* |  |  |
| Negative local amplitude | 0.31 | .733 | .733 | .737 | .737 |  |  |
| Late-positive local amplitude | 6.59 | .002 | .004 | .002 | .004 |  |  |
| Negative-to-positive swing | 11.35 | < .001 | < .001 | < .001 | < .001 |  |  |
| Negative FAL50 | 10.55 | < .001 | < .001 | < .001 | < .001 |  |  |
| Late-positive FAL50 | 10.26 | < .001 | < .001 | < .001 | < .001 |  |  |
| Measure | *F*(2, 82) | LME *p* | Holm *p* | Permutation *p* | Permutation Holm *p* |  |  |
| Negative-to-positive transition time | 11.05 | < .001 | < .001 | < .001 | < .001 |  |  |
| Rise rate | 14.56 | < .001 | < .001 | < .001 | < .001 |  |  |
| **C. Pairwise follow-ups for measures with a significant Holm-corrected omnibus Domain effect** |  |  |  |  |  |  |  |
| Paired comparisons were Holm-corrected across the three contrasts within each measure. Permutation *p* values were obtained using participant-level sign flipping and corrected in the same manner. |  |  |  |  |  |  |  |
| Measure | Contrast | Mean difference | 95% CI | Cohen’s *d*<sub>*z*</sub> | *t*(41) | Paired Holm *p* | Permutation Holm *p* |
| Late-positive amplitude (µV) | G − A | −2.816 | [−3.974, −1.658] | −0.76 | −4.91 | < .001 | < .001 |
|  | L − A | −0.912 | [−2.614, 0.790] | −0.17 | −1.08 | .286 | .289 |
|  | L − G | 1.905 | [0.054, 3.756] | 0.32 | 2.08 | .088 | .075 |
| Swing (µV) | G − A | −2.815 | [−3.964, −1.666] | −0.76 | −4.95 | < .001 | < .001 |
|  | L − A | −0.468 | [−1.862, 0.926] | −0.10 | −0.68 | .502 | .502 |
|  | L − G | 2.347 | [1.066, 3.628] | 0.57 | 3.70 | .001 | .002 |
| Negative FAL50 (ms) | G − A | −21.227 | [−31.412, −11.042] | −0.65 | −4.21 | < .001 | < .001 |
|  | L − A | −2.322 | [−13.901, 9.257] | −0.06 | −0.41 | .687 | .716 |
|  | L − G | 18.905 | [10.136, 27.674] | 0.67 | 4.35 | < .001 | < .001 |
| Late-positive FAL50 (ms) | G − A | 23.337 | [−5.209, 51.883] | 0.26 | 1.65 | .106 | .106 |
|  | L − A | 66.91 | [42.341, 91.479] | 0.85 | 5.50 | < .001 | < .001 |
|  | L − G | 43.572 | [7.075, 80.069] | 0.37 | 2.41 | .041 | .037 |
| Negative-to-positive transition time (ms) | G − A | 44.251 | [15.562, 72.940] | 0.48 | 3.12 | .007 | .009 |
|  | L − A | 69.346 | [44.824, 93.868] | 0.88 | 5.71 | < .001 | < .001 |
|  | L − G | 25.095 | [−11.028, 61.218] | 0.22 | 1.40 | .168 | .172 |
| Rise rate (µV/ms) | G − A | −0.014 | [−0.0195, −0.0085] | −0.80 | −5.18 | < .001 | < .001 |
|  | L − A | −0.008 | [−0.0130, −0.0030] | −0.50 | −3.26 | .004 | .004 |
|  | L − G | 0.005 | [0.0003, 0.0097] | 0.34 | 2.17 | .036 | .032 |

*Note.* Confidence intervals are unadjusted paired 95% confidence intervals. Statistical significance was evaluated using Holm-adjusted *p* values. A = Algebraic; G = Graphical; L = Lexical; FAL50 = 50% fractional-area latency.

**Supplementary Table S4.**
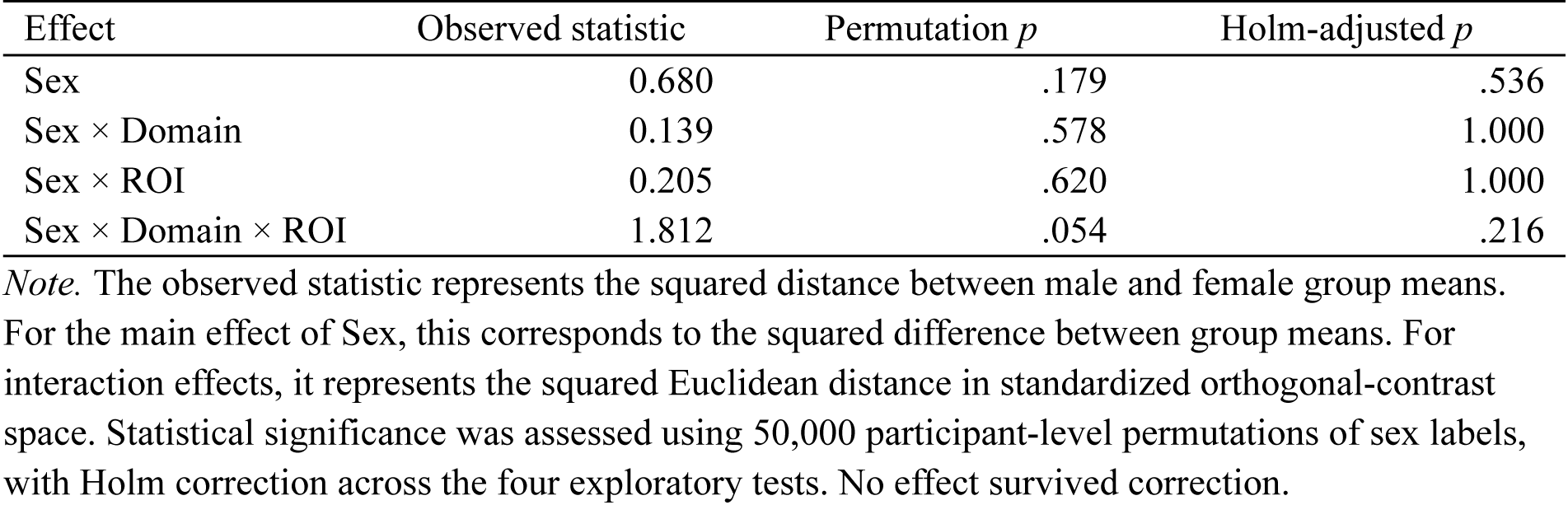
Exploratory tests of sex-related variation in the 200–450-ms incongruency effect. Tests were based on 50,000 participant-level permutations and Holm-corrected across the four exploratory effects. The sample comprised 32 men and 10 women.

**Supplementary Table S5.** Valid ERP trials retained across domains and congruency conditions.

| Domain | Congruency | *N* | Mean valid trials | Min | Max |
|---|---|---|---|---|---|
| Algebraic | Congruent | 42 | 36.19 | 26 | 40 |
| Algebraic | Incongruent | 42 | 37.95 | 30 | 40 |
| Graphical | Congruent | 42 | 37.86 | 29 | 40 |
| Graphical | Incongruent | 42 | 38.12 | 30 | 40 |
| Lexical | Congruent | 42 | 38.07 | 34 | 40 |
| Lexical | Incongruent | 42 | 38.50 | 31 | 40 |

*Note.* Values indicate the number of valid ERP trials retained per participant within each Domain × Congruency condition. All 42 participants contributed at least 25 valid trials to each condition. The maximum possible number was 40 trials per condition. No trial-count equalization or subsampling was applied.

## Notes

### Competing Interest Statement

The authors have declared no competing interest.

